# Beyond Binding: Defining and Benchmarking Site-Level Perturbation Response in miRNA Target-Site Predictors

**DOI:** 10.64898/2026.12.09.772473

**Authors:** Yihang Hu, Qingnan Xu, Xingqing Li, Caizhi Liao

## Abstract

MicroRNA (miRNA) target-site predictors, trained only to recognise binding, are used to judge whether sequence variants in target sites weaken regulation, yet whether their score changes follow measured effects has not been tested. We formalize the property this use relies on, site-level perturbation response, as an evaluation task with four endpoints: the direction of an edit’s effect, the ordering of edits, the response to the part of the duplex that changed, and whether an edit has an effect at all. Because perturbation data contain shortcuts, each primary metric is built so that a predictor-free reference scores 0.5. We benchmark seven predictors on three experimental resources: 1,895 curated wild-type–mutant pairs, 2,277 double mutants of a miR-17 site and 5,040 reporter site pairs. Conventional metrics mostly measured shortcuts: a seed-match lookup reached 0.950 concordance, and a position-based heuristic exceeded every predictor on the mutagenesis landscape. After control, the capabilities dissociated and no predictor was reliable in every scenario. Classical tools led on noncanonical sites but could not rank substitutions at the same positions, and most predictors defaulted to one direction when seed–3′ spacing changed. We release the benchmark with scenario-specific guidance for choosing predictors.

## 1 Introduction

MicroRNAs guide Argonaute (AGO) proteins to partially complementary sites in target transcripts. Pairing to the miRNA seed (nucleotides 2–7) is the main determinant of repression, although it is neither necessary nor sufficient [1], [2]. Target prediction has moved from seed and conservation rules [3], [4] to thermodynamic duplex models [5], [6] and then to deep networks trained on chimeric-read and crosslinking data [7], [8], [9]. These predictors are now also used for a question they were not built for: whether a mutation or a disease-associated variant in a target site will weaken regulation [10], [11], [12].

That use rests on an untested assumption. A predictor that separates binding from non-binding sites need not change its score in the right direction, or by the right relative amount, when one site is edited. Variant resources already report this score change: dbMTS gives the largest absolute difference between allele scores for TargetScan, miRanda and RNAhybrid [11], and PolymiRTS the difference in TargetScan context+ score [12]. Neither tests whether these differences agree with measured changes in repression, and existing benchmarks do not test it either. A recent perspective separated miRNA target prediction into binding-site and target-gene prediction and called for a benchmark for each [13]; neither involves editing a site. We therefore treat the property that variant interpretation relies on as an evaluation task in its own right, complementary to both. We call it *site-level perturbation response*: the change in a predictor’s score between a wild-type (WT) site and its mutant (MUT), compared with the measured change in repression. To our knowledge, no study has compared the score changes of existing predictors with such measurements; the closest work validated one SNP-effect tool on 16 curated luciferase cases [14].

Evaluating this task fairly is difficult for two reasons. First, a sequence change can be judged in four ways that need not agree: whether the edit weakens repression at all (*direction*), whether its effect is larger or smaller than that of other edits to the same site (*ordering*), whether the predictor responds to the part of the duplex that changed, whether seed pairing, 3′ pairing or the spacing between them (*targeting architecture*), and whether the score changes more for edits that have a reproducible effect than for edits that have none (*effect detection*). Each needs its own endpoint. Second, perturbation data contain regularities that a predictor can exploit without modelling a specific sequence change. Curated mutations nearly always destroy the seed match and are reported as loss of function; in mutagenesis libraries, the position of an edit largely sets its effect; and in reporter panels, one direction of change is often much more common than the other. Similar problems are known in binding-site benchmarks, where the construction of negative examples let models exploit miRNA frequency instead of targeting rules [15], a case of shortcut learning [16]. We therefore pair every metric with a predictor-free reference that uses only the relevant regularity, choose the primary metric so that this reference scores exactly 0.5, and report a measurement ceiling next to it.

We apply this design to seven predictors from four model families on three published resources, each chosen to isolate a question: curated WT–MUT reporter pairs for direction [17], a saturation mutagenesis library for ordering [18], and a reporter panel of designed site architectures for targeting architecture and effect detection [19]. Two findings stand out. First, on perturbation data, conventional metrics mostly measure the regularities: a seed lookup, the positions of an edit and the majority direction reproduce much of the headline performance. Second, once these are controlled, the capabilities dissociate: each predictor family has its own strengths and blind spots, and no predictor is reliable in every scenario. Which predictor to trust therefore depends on the variant at hand.

Our contributions are:

1. **A benchmark for an untested use**. We formalize site-level perturbation response, with a paired evaluation unit and four endpoints, and benchmark it on three experimental resources with frozen predictions, recorded provenance and a script that regenerates every reported number.
2. **A reference-controlled evaluation framework**. Each primary metric is constructed so that a predictor-free reference scores exactly 0.5, by restricting the evaluation set or by choosing the metric; the construction applies to any perturbation benchmark.
3. **Capability profiles and scenario guidance**. We show that the capabilities dissociate across predictors, derive guidance for choosing a predictor for a given variant scenario (Table 3), and identify concrete targets for model development.

## 2 Related Work

### miRNA target prediction

Early algorithms scored seed matches, conservation and site context, as in miRanda [3] and TargetScan [4], [20]. Duplex-energy tools such as RNAhybrid [5] and RNAduplex [6] remain widely used for scoring individual sites. McGeary et al. measured AGO binding affinities, related them to repression, and trained a convolutional network that predicts 12-mer affinities [21]. Chimeric-read data from CLASH [22] and chimeric eCLIP [23] enabled deep site-level classifiers. These include miRBind [24] and its successor miRBind2 [7], Mimosa [8], TargetNet [25], and the CNN of Hejret et al. [9]. The miRBench authors retrained that CNN on chimeric eCLIP data [23] and distribute it as CNN_Manakov [15]; we call it the Manakov CNN. All of these classifiers are trained to recognise binding, not to rank the effects of edits to a site.

### Benchmarking and bias

miRBench showed that a miRNA-frequency bias in how negative examples were built inflated the reported performance of binding-site predictors and impaired their generalisation [15]. The same group later argued for separate binding-site and target-gene benchmarks [13]. Guidelines for neutral benchmarking call for a predefined scope, fair parameterisation, and interpretation against the benchmark’s purpose [26]. We extend this line of work from biased negatives in binding data to regularities in perturbation data, and quantify each regularity with a reference that needs no model.

### Variant-effect resources for miRNA sites

MicroSNiPer [10], mrSNP [14], PolymiRTS [12] and dbMTS [11] report allele score differences from existing predictors (Section 1), validated only on small sets of luciferase cases [14] or on clinical labels [11].

### Experimental resources for target-site perturbation

Massively parallel reporter assays (MPRAs) have measured how sequence variation in miRNA sites changes repression [27]. The miSFIT system measured the effects of single- and double-nucleotide variants in a synthetic miR-17 response element [18]. Hall et al. showed that extensive 3′ pairing can support binding and repression without a canonical seed [19]. miRVerified curates experimentally supported human miRNA–target interactions, including documented site mutations [17]. Two of these studies fitted new models to their measurements [19], [27], and one related RNAhybrid duplex energy to repression [27], but none compared several existing predictors on the same variants.

### Zero-shot variant-effect evaluation

In protein modelling, a variant is scored by the change in a model’s output between the wild-type and mutant sequence, and this change is compared with deep mutational scans [28], [29]. Sequence models of noncoding variants are evaluated in the same way [30]. We apply this paradigm to miRNA target sites, where it has not been used to compare predictors.

## 3 Problem Formulation and Evaluation Framework

### 3.1 Site-level perturbation response

Let *m* be a miRNA, *x*_WT_ a target site and *x*_MUT_ a mutant of it. Let *E*(*x*) be the measured target level, with larger values meaning weaker repression. Let *S*_*k*_(*m, x*) be the score of predictor *k*, oriented so that larger values mean stronger predicted targeting. The measured and predicted responses are

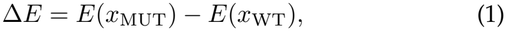

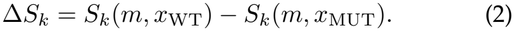

Both are positive when the mutation weakens targeting (Fig. 1B).

**Fig. 1.**
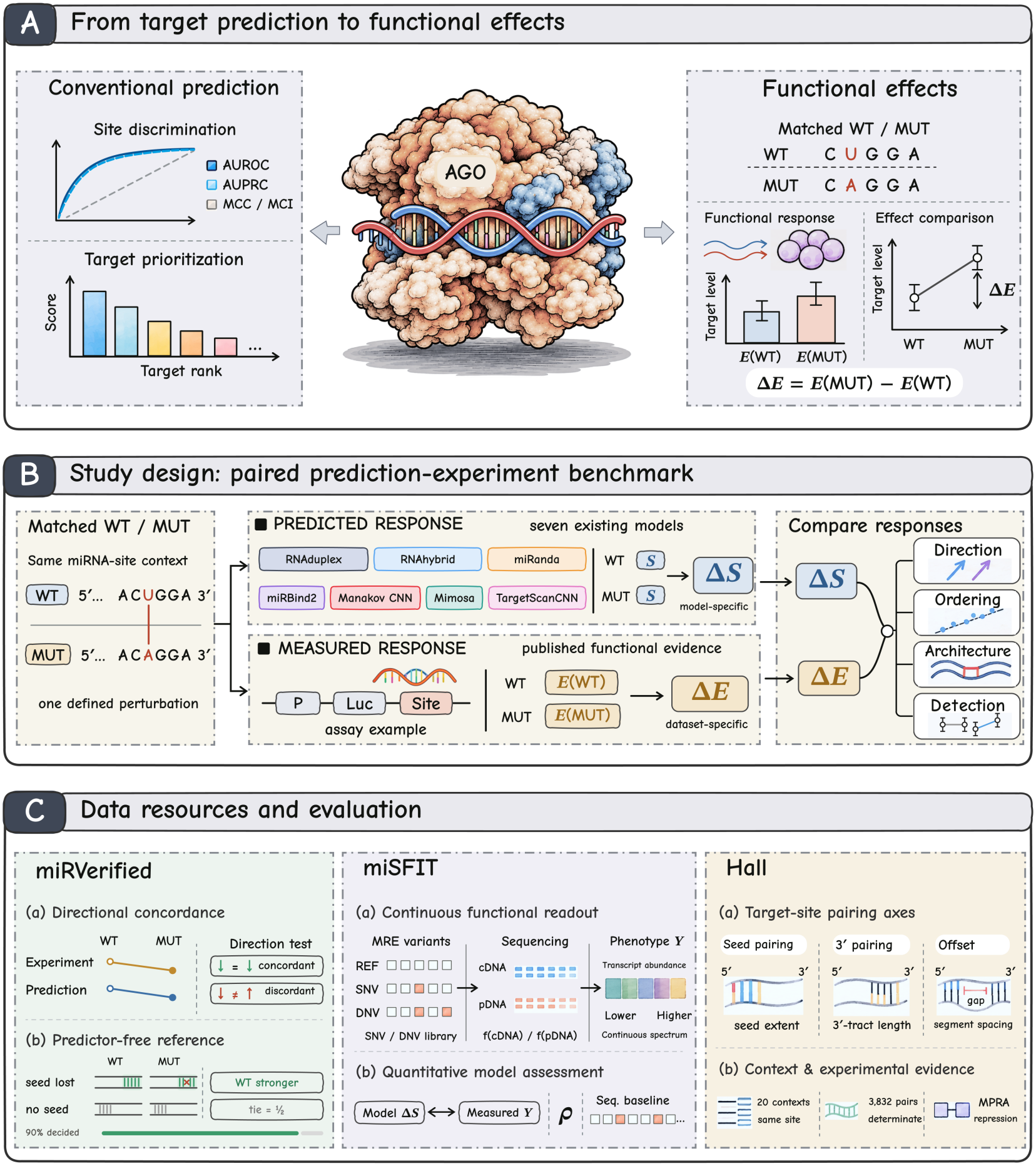
Benchmark overview. (A) Conventional target prediction asks whether a site is recognised and how targets are ranked; functional effects concern how a defined sequence change between a wild-type (WT) site and its mutant (MUT) alters the measured target level. (B) For each WT/MUT pair, seven predictors give a predicted response Δ*S* = *S*(WT) *− S*(MUT), with scores oriented so that larger means stronger predicted targeting, and experiments give a measured response Δ*E* = *E*(MUT) *− E*(WT), with larger *E* meaning weaker repression; both are positive when the mutation weakens targeting. They are compared by direction, ordering, targeting architecture and effect detection (Detection), against predictor-free references and, where replicates exist, replicate agreement. (C) The three resources and their references: miRVerified (seed-match rule), miSFIT (sequence heuristic) and Hall (label prior on the seed, 3′-pairing and offset axes).

We use the paired unit for three reasons. First, it is *scale invariant*. Δ*S*_*k*_ is computed within one predictor, and every metric below depends only on the order of scores (for effect detection, after the rank transform defined below). Predictors with incommensurable outputs can therefore be compared, which is a known difficulty for target-gene benchmarks [13]. Second, it *controls context*. WT and MUT are measured in the same assay, cells and miRNA dose, so these factors cancel within a pair. In the Hall panel, 3,832 of 5,040 strict site pairs (76%) kept the same direction across all four replicate measurements in two cell lines (F9 and HeLa), so pair-level directions are largely robust to cellular context. Third, it supports *attribution*. The miRNA and the flanking sequence are fixed, so a difference in response can be assigned to the defined edit.

### 3.2 Endpoints and metrics

We compare Δ*S*_*k*_ with Δ*E* under four endpoints. They answer different questions and are never pooled.

#### Direction

Given a set *P* of WT–MUT pairs with known measured direction, directional concordance is

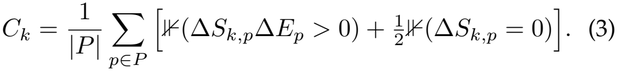

#### Ordering

Given a set *Q* of comparisons between two variants *u* and *v* of the same site, pairwise ordering is the fraction of comparisons in which the variant with the higher score has the lower measured level. With *a* = *S*_*k,u*_ *− S*_*k,v*_ and *b* = *E*_*v*_ *− E*_*u*_,

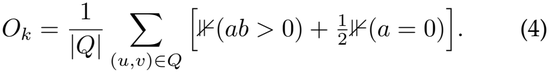

#### Targeting architecture

For pairs of designed sites, the predicted direction is the sign of the score difference. With unequal numbers of pairs in the two directions, we use balanced accuracy, the mean of the per-direction recalls: 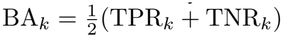.

#### Effect detection

Given pairs with a reproducible effect (*P* ^+^) and pairs without one (*P* ^0^), |Δ*S*_*k*_| compared across pairs with different WT sites is not invariant to monotone rescaling (e.g., probability vs logit), so we replace each site score by its percentile rank *r*_*k*_ among the evaluation sites of the same miRNA. Effect detection is the area under the ROC curve (AUC) of |Δ*r*_*k*_| for *P* ^+^ versus *P* ^0^, ties counted 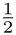 .

### 3.3 Reference-controlled metrics

A conventional metric mixes two sources of performance: the regularities of the data described in Section 1 and sequence-specific modelling. We separate them with explicit references.

**Definition 1** (Predictor-free reference). A predictor-free reference *R* for a task is a scoring rule that uses only information available without any predictor: a mechanism annotation, the positions and simple pairing features of an edit, or the distribution of labels.

**Definition 2** (Reference-controlled metric). A metric *M* on an evaluation set is reference-controlled for *R* if 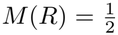 and a perfect predictor attains *M* = 1.

A reference-controlled metric places any predictor on a common scale. A value above 0.5 means that the predictor carries information the reference does not have. Its chance-corrected form is 0 for the reference and 1 for a perfect predictor. For concordance and pairwise ordering, with ties counted 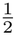, this form is Somers’ *D*_*xy*_ = 2*C −* 1 [31], [32]. For balanced accuracy it is Youden’s *J* = 2 BA *−* 1 [33], and for AUC it is 2 AUC *−* 1, again Somers’ *D*.

**Proposition 1**. The following constructions give reference-controlled metrics. (a) If the evaluation set is restricted to the units on which *R* abstains, and abstentions are scored as ties, then 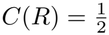 in (3). (b) If *R* is a function of features *z* and *Q* is restricted to comparisons within strata of constant *z*, then 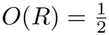 in (4). (c) For any reference that predicts a constant direction, 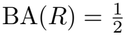. (d) For any reference whose |Δ*r*| is the same for all pairs, 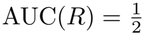.

*Proof*. In (a) and (b), every unit or comparison is a tie for *R* and contributes 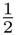. In (c), one per-direction recall is 1 and the other is 0. In (d), every comparison is a tie. □

The framework therefore offers two ways of controlling for a regularity. One restricts the evaluation set to units on which the reference has no information, as in (a) and (b). The other chooses a metric that the reference cannot improve, as in (c). Conventional metrics are still reported, and the reference’s score on them shows how much of the headline number the regularity explains. A ceiling bounds the attainable score. Where replicates exist, we use replicate agreement as a noise ceiling [34]. It is reported alongside the predictors and is not used to rescale them. For the main analysis, the references and primary metrics were fixed by the criterion that the reference must score exactly 0.5 before any predictor was compared with them. Section 4 gives the concrete reference, primary metric and ceiling for each resource (Table 1).

**TABLE 1.** Benchmark Composition, Simple References and Ceilings.

| Task / subset | Unit | *N* | Dependence units | Label balance / outcome | Simple reference \| ceiling |
|---|---|---|---|---|---|
| *miRVerified (curated WT–MUT)* |  |  |  |  |  |
| All records | WT–MUT pair | 1,895 | 1,123 PMIDs | 100% WT-favorable | seed rule 0.950 \| 1.000 |
| Canonical WT site, seed destroyed or weakened | WT–MUT pair | 1,696 | 1,042 PMIDs | 100% WT-favorable | seed rule 1.000 \| 1.000 |
| Noncanonical WT site (primary) | WT–MUT pair | 182 | 130 PMIDs | 100% WT-favorable | seed rule 0.500 (abstains) \| 1.000 |
| Outside both strata | WT–MUT pair | 17 | – | 100% WT-favorable | – |
| *miSFIT (miR-17 MRE mutagenesis)* |  |  |  |  |  |
| SNV | variant | 69 | 23 positions | continuous *Y* (3 replicates) | – |
| DNV, global | variant | 2,277 | 253 position pairs | continuous *Y* (3 replicates) | heuristic *ρ* 0.846 \| replicate *ρ* 0.897 |
| DNV, within position pair (E2-all) | comparison | 9,108 | 253 position pairs | ordering of *Y* | heuristic 0.689 \| replicate 0.736 |
| DNV, strictly matched (E2-strict; primary) | comparison | 1,386 | 600 strata / 253 pairs | ordering of *Y* | heuristic 0.500 (ties) \| replicate 0.747 |
| *Hall (MPRA repression)* |  |  |  |  |  |
| Seed axis (primary) | site pair | 3,431 | 336 sites | majority 54.8%; median \|Δ*E*\| 0.405 | BA 0.500 \| 1.000 |
| 3′-pairing axis | site pair | 299 | 334 sites | majority 62.2%; median \|Δ*E*\| 0.233 | BA 0.500 \| 1.000 |
| Offset axis (primary) | site pair | 102 | 204 sites (none shared) | majority 69.6%; median \|Δ*E*\| 0.076 | BA 0.500 \| 1.000 |
| Effect detection (primary) | site pair | 5,040 | 336 sites | 3,832 reproducible vs 1,208 not | AUC 0.500 \| – |

Source sizes: miRVerified v3, 1,913 curated records → 1,895 eligible records; miSFIT 69 SNVs (23 positions × 3) and 2,277 DNVs (253 position pairs × 9); Hall 431 sites × 20 contexts → 5,040 strict pairs → 3,832 determinate pairs. Simple references carry no model information: the seed rule abstains (0.5) on noncanonical sites, the sequence heuristic ties every strictly matched comparison, any constant direction scores 0.5 in balanced accuracy (BA), and a constant score 0.5 in AUC. Hall ceilings are 1 because determinate pairs require unanimous replicate directions.

## 4 Benchmark Construction

### 4.1 Task 1: curated WT–MUT direction (miRVerified)

We used the third release of miRVerified [17], a manually curated set of 1,913 experimentally validated human miRNA–mRNA interactions. Each record gives the mature miRNA, the WT site tested in a reporter assay, the mutated site and the source publication (PubMed identifier, PMID). A model-blind eligibility check kept 1,895 records with valid, alignable WT and MUT sequences and excluded 18. These records come from 1,123 publications. Sites are short (1–39 nt) and miRNAs are 17–25 nt long. Every source reports the WT site as the more strongly repressed member (Δ*E >* 0), so concordance here measures sensitivity to the reported disruption, not two-class accuracy.

Each record was annotated from sequence alone, without reference to any predictor output. The WT site was assigned to a canonical class (8mer, 7mer-m8, 7mer-A1 or 6mer) [1], [2] or to the noncanonical class, and the WT*→*MUT transition was recorded. The *canonical stratum* (1,696 records) contains records with a canonical WT site whose seed match the mutation destroys or weakens; in all but one, the seed match is destroyed. The *noncanonical stratum* (182 records from 130 publications) contains records whose WT site matches no canonical class. This stratum is defined from sequence and does not coincide with the source’s own seed annotation: the curators annotate 59 of the 182 records as canonical, typically because they used a different miRNA isoform or alignment. The other 17 records belong to sparse classes and are kept in all overall analyses.

#### Reference and primary metric

The *seed-match rule* predicts WT as stronger whenever the annotation records a destroyed or weakened canonical seed match, and abstains otherwise. By Proposition 1(a), concordance on the noncanonical stratum, where the rule always abstains, is the primary metric. The ceiling is 1.

#### Post hoc pairing-loss reference

Most noncanonical mutations replace paired positions with mismatches, so we added a second reference for this stratum after the predictor results had been seen. For a miRNA and a site, it takes the maximum number of Watson–Crick pairs over all ungapped alignments of the miRNA against the reversed site. It calls WT stronger when this number is larger for WT than for MUT, MUT stronger when it is smaller, and a tie otherwise, and it uses no thermodynamic or learned parameters. Because it was defined post hoc, it is reported as a secondary reference, not as a primary metric. We then checked it on an independent resource, the Hall pairs whose seed-match class does not change (Section 4.3).

### 4.2 Task 2: ordering in a mutagenesis landscape (miSFIT)

We used the processed measurements released by Michaels et al. [18] (raw reads under BioProject PRJNA516224). The response element is the 23-nt perfect complement of miR-17, so target position *p* pairs with miRNA position 24 *− p*. The library contains 69 single-nucleotide variants (SNVs; 23 positions *×* 3 substitutions) and 2,277 double-nucleotide variants (DNVs; 253 position pairs *×* 9 allele combinations). The readout *Y* is the log_2_ ratio of a variant’s frequency in complementary DNA to its frequency in plasmid DNA. Higher *Y* means higher transcript abundance and weaker repression, so *Y* plays the role of *E*. Each variant has three replicate measurements, and we use their mean except when computing replicate agreement. The G·U status of each substitution was derived from the substituted base and its pairing partner in miR-17.

We evaluate ordering at three levels. *Global association* is Spearman’s *ρ* between Δ*S*_*k*_ and *Y*, computed separately for SNVs and DNVs and, to isolate positional information, on the 253 position-pair means. *E2-all* applies (4) to all 9,108 comparisons between DNVs at the same position pair, which removes the position of the edit. *E2-strict* further restricts these to 1,386 comparisons within 600 strata matched on position pair, the G·U status of both substitutions and the change in GC content (ΔGC).

#### References and primary metric

The *sequence heuristic* is a ridge regression (*α* = 1) on 47 features: 23 mutated-position indicators, 23 position-specific G·U indicators and ΔGC. Out-of-fold predictions come from five folds grouped by position pair, so no position pair is used for both fitting and prediction. Its features are constant within an E2-strict stratum, so by Proposition 1(b) E2-strict is the primary metric. Two further references bound the task from above. The *SNV-additive reference* predicts each DNV as the sum of its two measured SNV responses; it uses experimental data and is an upper reference, not a competing predictor. *Replicate agreement* (replicate 1 against the mean of replicates 2–3) is a conservative noise ceiling.

### 4.3 Task 3: targeting architecture (Hall)

We used the MPRA count data of Hall et al. [19]. The panel contains 431 sites designed for miR-124 or miR-155 that vary in seed pairing, 3′-pairing segment and the offset between them. Each site was embedded in 20 sequence contexts within a 175-nt reporter and measured in F9 and HeLa cells, with two biological replicates each, after transfection of the cognate or a mock miRNA. For each site, cell line and replicate, counts per million were summed over the 20 contexts, and the target level is the log_2_ ratio of cognate to mock abundance, normalised by the same ratio for the no-site controls. The site-level value is the mean over the four cell-line and replicate combinations.

A strict site pair joins two sites of the same miRNA that differ in exactly one design attribute while the other two are fixed. This gives 4,536 pairs on the seed axis, 336 on the 3′-pairing axis and 168 on the offset axis, 5,040 in total. A pair is *determinate* when all four replicate-level differences have the same nonzero sign. We analyse the 3,832 determinate pairs: 3,431 on the seed axis, 299 on the 3′-pairing axis and 102 on the offset axis. The other 1,208 pairs have no reproducible direction; they are excluded from the direction analyses and form *P* ^0^ for effect detection, with the determinate pairs as *P* ^+^.

#### Reference and primary metric

The reference is the *label prior*, the accuracy of always predicting an axis’s majority direction. By Proposition 1(c), balanced accuracy is the primary metric. We also report the fraction of pairs that each predictor assigns to the majority direction, and accuracy by quartile of |Δ*E*|. Determinate pairs require unanimous replicate directions, so the ceiling is 1. For effect detection, a constant score gives AUC 0.5 (Proposition 1(d)); ranks are taken among the 336 sites in these pairs, a transform adopted after the native-scale results were known (Supplementary Section S4). Post hoc, we add a seed-class-change reference and restrict to pairs of equal seed-match class, where it ties (Proposition 1(a)). Replicate disagreement marks a small or absent effect, not a proven zero effect, and no ceiling is available because *P* ^+^ and *P* ^0^ are defined from the same replicates.

#### Added analyses

Effect detection and the Hall check of the pairing-loss reference were added after the main analysis; their pair sets, metrics and decision rules were specified in writing before either was computed (Supplementary Section S4). The Hall check uses the 2,640 determinate pairs whose two sites have the same canonical seed-match class, the analogue of the noncanonical stratum, and computes the pairing count from the designed site sequences, averaged over the 20 contexts.

### 4.4 Predictors and input contracts

We evaluated seven predictors from four families (Supplementary Table S1): two duplex-energy tools, RNAduplex (ViennaRNA 2.7.0) [6] and RNAhybrid 2.1.2 [5]; an alignment-and-heuristic tool, miRanda 3.3a [3]; three deep site-level binding classifiers, miRBind2 [7], the Manakov CNN (CNN_Manakov in miRBench 1.0.3) [9], [15] and Mimosa [8]; and an affinity-regression CNN trained on AGO–miRNA binding affinities measured for six miRNAs, including the two Hall miRNAs, miR-124 and miR-155, TargetScanCNN (TargetScanCnn_McGeary2019 in miRBench 1.0.3) [15], [21]. Each predictor was run from a frozen implementation with a recorded version or commit, checkpoint hash, input adapter and score orientation. No predictor was retrained, fine-tuned or calibrated on benchmark data.

#### Score orientation

RNAduplex and RNAhybrid report a minimum free energy, which we negated. miRanda’s maximum local alignment score, the binding probabilities of the classifiers and TargetScanCNN’s predicted log affinity were used as reported. Larger oriented scores therefore always mean stronger predicted targeting.

#### Inputs

The classical tools received the miRNA and the site sequence directly in Tasks 1 and 2, and the full 175-nt reporter in Task 3. The learned models used their native encoders (Supplementary Table S2). Each pads short inputs with its own missing-value token; these fills are model-internal, not biological context. In Task 3, the learned models scored a fixed 50-nt locus containing the site (40 nt for Mimosa), and each site’s score was averaged over its 20 contexts. Every scored window contains the full designed site, and miRBind2, which saw only the 50-nt locus, reached the joint-highest 3′-axis balanced accuracy (0.991), so the shorter window does not by itself prevent 3′ pairing from being scored.

#### TargetScanCNN

We used the model’s official inference path. The first 10 nt of the miRNA are paired with every 12-nt window of the target, and the score is the maximum predicted log affinity. The model was trained on 12-mers whose ends are padded with an unknown-base token, so that sites at a sequence end can be scored [21]. We therefore padded every target with three such tokens on each side. Without this padding, a seed match at the 3′ end of an isolated site falls outside every window (Supplementary Section S3). The checkpoint’s SHA-256 hashes match those of the authors’ released model.

#### Coverage and exclusions

Five predictors scored every Task-1 record. miRanda failed on 14 records and TargetScanCNN on 8 (targets shorter than 12 nt); these are reported as failures and removed from the denominator, not counted as errors, so their concordances use slightly smaller denominators than the seed rule. All predictors scored all Task-2 variants and all 8,620 Task-3 inputs. Two other published predictors were excluded before any results were inspected, because their input contracts cannot represent the short Task-1 sites without inventing flanking sequence: the original miRBind requires a 50-nt target [24] and TargetNet a target longer than 40 nt [25].

### 4.5 Statistical analysis

Intervals are percentile 95% bootstrap intervals with *B* = 10,000 replicates. Each resource is resampled at its unit of dependence: publications (PMID clusters) for Task 1, including within each stratum; the 23 mutated positions for Task 2, with each comparison weighted by the product of the resampling weights of its two positions; and sites for Task 3, with each pair weighted by the product of the weights of its two sites. The 102 offset pairs share no sites, so an ordinary pair bootstrap is also valid on that axis; we report it as a sensitivity analysis. Differences between predictors on the same units use paired resampling of the same clusters. Random seeds were fixed in advance for each resource. Intervals are not adjusted for multiple comparisons; conclusions rest on the primary metrics fixed in Section 3.3.

### 4.6 Training-data overlap audit and reproducibility

For the learned classifiers, a record was flagged when its WT or MUT target overlapped a documented training example, from the Manakov2022 split of miRBench used by the Manakov CNN and miRBind2 [7], [15] or the miRAW set shipped with Mimosa [8]: the same miRNA (nucleotides 1–20) and an exact *k*-mer of the benchmark target, *k* = min(20, target length), for targets of at least 15 nt. The criterion was fixed before any outcome was examined.

A single script regenerates every reported value from the frozen predictions.

## 5 Results

Table 2 lists the primary metric of every predictor on every task with its interval and chance-corrected form.

**TABLE 2.**
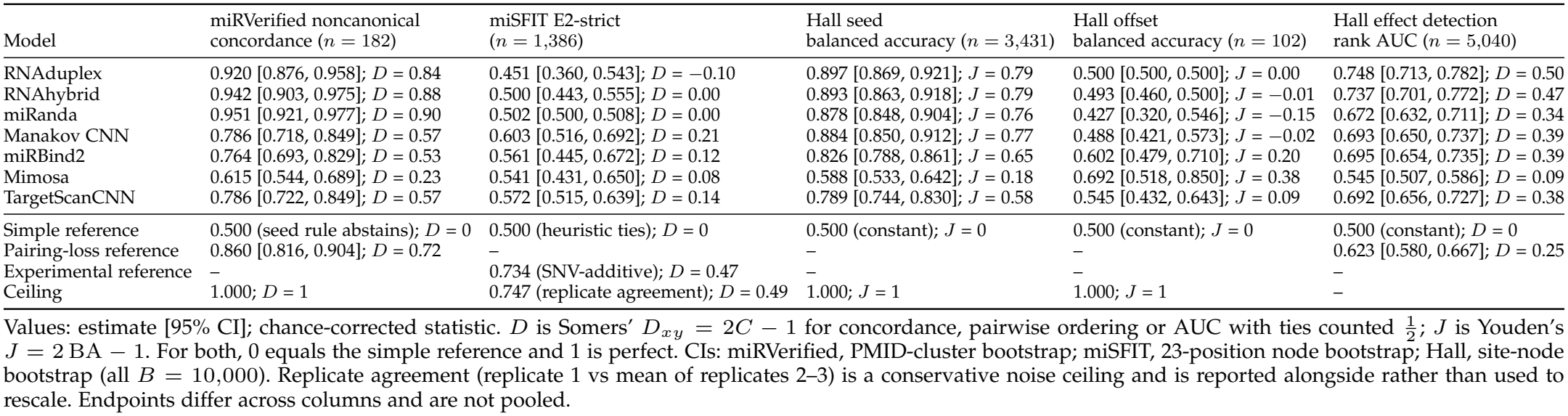
Predictor Performance on the Reference-Controlled Primary Metrics.

| Model | miRVerified noncanonical<br>concordance (*n* = 182) | miSFIT E2-strict<br>(*n* = 1,386) | Hall seed<br>balanced accuracy (*n* = 3,431) | Hall offset<br>balanced accuracy (*n* = 102) | Hall effect detection<br>rank AUC (*n* = 5,040) |
|---|---|---|---|---|---|
| RNAduplex | 0.920 [0.876, 0.958]; *D* = 0.84 | 0.451 [0.360, 0.543]; *D* = −0.10 | 0.897 [0.869, 0.921]; *J* = 0.79 | 0.500 [0.500, 0.500]; *J* = 0.00 | 0.748 [0.713, 0.782]; *D* = 0.50 |
| RNAhybrid | 0.942 [0.903, 0.975]; *D* = 0.88 | 0.500 [0.443, 0.555]; *D* = 0.00 | 0.893 [0.863, 0.918]; *J* = 0.79 | 0.493 [0.460, 0.500]; *J* = −0.01 | 0.737 [0.701, 0.772]; *D* = 0.47 |
| miRanda | 0.951 [0.921, 0.977]; *D* = 0.90 | 0.502 [0.500, 0.508]; *D* = 0.00 | 0.878 [0.848, 0.904]; *J* = 0.76 | 0.427 [0.320, 0.546]; *J* = −0.15 | 0.672 [0.632, 0.711]; *D* = 0.34 |
| Manakov CNN | 0.786 [0.718, 0.849]; *D* = 0.57 | 0.603 [0.516, 0.692]; *D* = 0.21 | 0.884 [0.850, 0.912]; *J* = 0.77 | 0.488 [0.421, 0.573]; *J* = −0.02 | 0.693 [0.650, 0.737]; *D* = 0.39 |
| miRBind2 | 0.764 [0.693, 0.829]; *D* = 0.53 | 0.561 [0.445, 0.672]; *D* = 0.12 | 0.826 [0.788, 0.861]; *J* = 0.65 | 0.602 [0.479, 0.710]; *J* = 0.20 | 0.695 [0.654, 0.735]; *D* = 0.39 |
| Mimosa | 0.615 [0.544, 0.689]; *D* = 0.23 | 0.541 [0.431, 0.650]; *D* = 0.08 | 0.588 [0.533, 0.642]; *J* = 0.18 | 0.692 [0.518, 0.850]; *J* = 0.38 | 0.545 [0.507, 0.586]; *D* = 0.09 |
| TargetScanCNN | 0.786 [0.722, 0.849]; *D* = 0.57 | 0.572 [0.515, 0.639]; *D* = 0.14 | 0.789 [0.744, 0.830]; *J* = 0.58 | 0.545 [0.432, 0.643]; *J* = 0.09 | 0.692 [0.656, 0.727]; *D* = 0.38 |
| Simple reference | 0.500 (seed rule abstains); *D* = 0 | 0.500 (heuristic ties); *D* = 0 | 0.500 (constant); *J* = 0 | 0.500 (constant); *J* = 0 | 0.500 (constant); *D* = 0 |
| Pairing-loss reference | 0.860 [0.816, 0.904]; *D* = 0.72 | – | – | – | 0.623 [0.580, 0.667]; *D* = 0.25 |
| Experimental reference | – | 0.734 (SNV-additive); *D* = 0.47 | – | – | – |
| Ceiling | 1.000; *D* = 1 | 0.747 (replicate agreement); *D* = 0.49 | 1.000; *J* = 1 | 1.000; *J* = 1 | – |

Values: estimate [95% CI]; chance-corrected statistic. *D* is Somers’ *D*<sub>*xy*</sub> = 2*C* − 1 for concordance, pairwise ordering or AUC with ties counted ½; *J* is Youden’s *J* = 2 BA − 1. For both, 0 equals the simple reference and 1 is perfect. CIs: miRVerified, PMID-cluster bootstrap; miSFIT, 23-position node bootstrap; Hall, site-node bootstrap (all *B* = 10,000). Replicate agreement (replicate 1 vs mean of replicates 2–3) is a conservative noise ceiling and is reported alongside rather than used to rescale. Endpoints differ across columns and are not pooled.

**TABLE 3.** What the Benchmark Supports When Interpreting Target-Site Variants.

| Scenario | Best-supported choice (evidence) | Caution |
|---|---|---|
| Edit destroys a canonical seed match | Five predictors detect the loss (≥0.983); a seed lookup gives the same answer | Neutral variants untested; miRBind2 (0.889), Mimosa (0.611) |
| WT site is noncanonical | Classical tools (0.920–0.951), above a pairing count (0.860) | Learned models (0.615–0.786) |
| Substitutions at the same positions | None reliable; best are Manakov CNN (0.603) and TargetScanCNN (0.572); measured SNV effects if available (0.734) | One perfectly complementary element; classical tools at chance (0.451–0.502) |
| Change in seed pairing | Five predictors (BA 0.83–0.90) | Mimosa (0.588) |
| Change in 3′ pairing | RNAduplex, RNAhybrid, miRBind2 (BA 0.991) | TargetScanCNN inverted (0.085) |
| Change in seed–3′ offset | None reliable; only Mimosa above chance (0.692) | RNAduplex, RNAhybrid, Manakov CNN call one direction |
| Does the edit matter at all? | Rank change in score: all but Mimosa (AUC 0.67–0.75) | Mimosa (0.545); raw probability differences mislead |

Values are the primary, stratum or reference metrics of Section 5 on miRVerified (rows 1–2), miSFIT E2-strict (row 3) and Hall (rows 4–7). BA, balanced accuracy. Evidence from the sequence spaces of this benchmark; see Section 6 for the scope of this guidance.

### 5.1 Direction: reliable where the seed decides, family-dependent elsewhere

In brief, predictors call the direction of curated mutations reliably when the seed match is destroyed, where a seed lookup does equally well, and differ sharply on noncanonical sites.

The seed-match rule covers 1,705 of the 1,895 records (90.0%): the canonical stratum and 9 sparse-class records with a weakened seed match. Because every reference is WT-favorable, it is correct on all of them (Fig. 2a). With its abstentions scored as ties, its overall concordance is 0.950. Predictors behave much like the rule on this stratum: five of them reached at least 0.983 on canonical sites, whereas miRBind2 reached 0.889 and Mimosa 0.611.

**Fig. 2.**
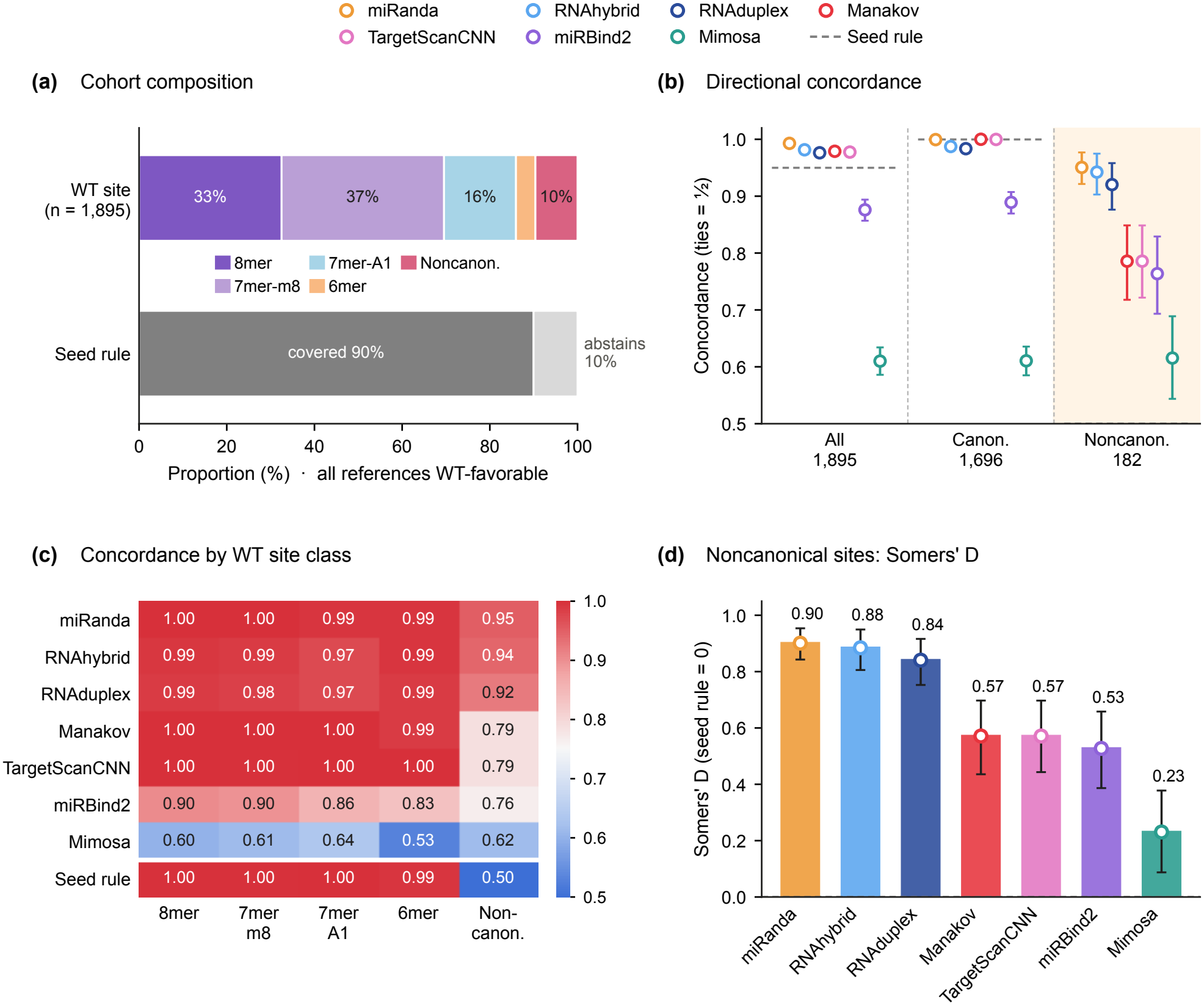
Directional sensitivity on curated WT–MUT pairs (miRVerified, *N* = 1,895). (a) Cohort composition by WT site class and coverage of the seed-match rule, which predicts WT as stronger when the mutation destroys or weakens a canonical seed match and abstains otherwise; every curated reference is WT-favorable. (b) Directional concordance, (WT-favorable + 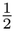 tie)/analysable pairs, overall and by stratum; the shaded noncanonical stratum, where the rule abstains, is primary. Dashed lines mark the seed rule. Error bars: PMID-cluster bootstrap 95% CIs (*B* = 10,000). (c) Concordance by WT site class; bottom row, seed rule; white marks 0.75 (*D* = 0.5). (d) Somers’ *D* on the noncanonical stratum (0 = seed rule, 1 = perfect).

Overall concordance (Fig. 2b) ranged from 0.610 for Mimosa to 0.993 for miRanda. RNAhybrid (0.982), the Manakov CNN (0.979), TargetScanCNN (0.977) and RNAduplex (0.976) were close behind miRanda. miRBind2 (0.876) and Mimosa scored below the seed rule. The five leading predictors exceeded it by only 0.026–0.043, and that margin can come only from the 190 records on which the rule abstains.

On the noncanonical stratum, where the rule scores 0.5, the predictor families separate (Fig. 2b, shaded; Fig. 2c). The three classical tools reached 0.920–0.951, or Somers’ *D* of 0.84–0.90. The Manakov CNN, TargetScanCNN and miRBind2 reached 0.764–0.786 (*D* = 0.53–0.57), and Mimosa 0.615 (Fig. 2d; Table 2). On the same 182 records, the classical tools exceeded the Manakov CNN and miRBind2 by 0.163 [0.116, 0.212] in mean concordance and TargetScanCNN by 0.152 [0.094, 0.210] (paired PMID-cluster bootstrap).

The classical tools’ lead is not explained by pair counting. The pairing-loss reference reached 0.860 [0.816, 0.904] on the noncanonical stratum (*D* = 0.72), and the classical tools exceeded it by 0.078 [0.030, 0.125], each with an interval that excluded 0. The same held on the Hall pairs whose seed-match class does not change, where the classical tools exceeded the pairing count by 0.232 [0.155, 0.309] in balanced accuracy. The pre-specified primary contrast on these pairs, the pairing count minus the Manakov CNN and miRBind2, reversed (*−*0.191 [*−*0.273, *−*0.109]), so we make no claim that learned models fall below a pairing count.

Direction calls are therefore reliable when a canonical seed match is destroyed, but there a seed lookup already suffices. On noncanonical sites, where a predictor must add information, the classical tools are the better choice, and their lead is not reducible to a base-pairing count.

### 5.2 Ordering: little resolution among substitutions at the same positions

In brief, agreement with the mutagenesis landscape comes mostly from which positions are mutated; among substitutions at the same positions, only two predictors keep a modest signal.

The miSFIT landscape depends strongly on position: substitutions in the seed-match region weaken repression most (Fig. 3a). On DNVs, the global rank correlation between predicted response and measured abundance was highest for the Manakov CNN (0.698) and miRBind2 (0.688). miRanda (0.604), TargetScanCNN (0.452), RNAhybrid (0.433) and RNAduplex (0.379) followed, and Mimosa was near zero (0.052). Much of this correlation reflects which positions are mutated. On the 253 position-pair means, the correlation rose to 0.777 for the Manakov CNN and 0.744 for miRBind2. The sequence heuristic, which knows only positions, G·U status and ΔGC, reached *ρ* = 0.846 and exceeded every predictor. The SNV-additive reference reached 0.802, and replicate agreement 0.897.

**Fig. 3.**
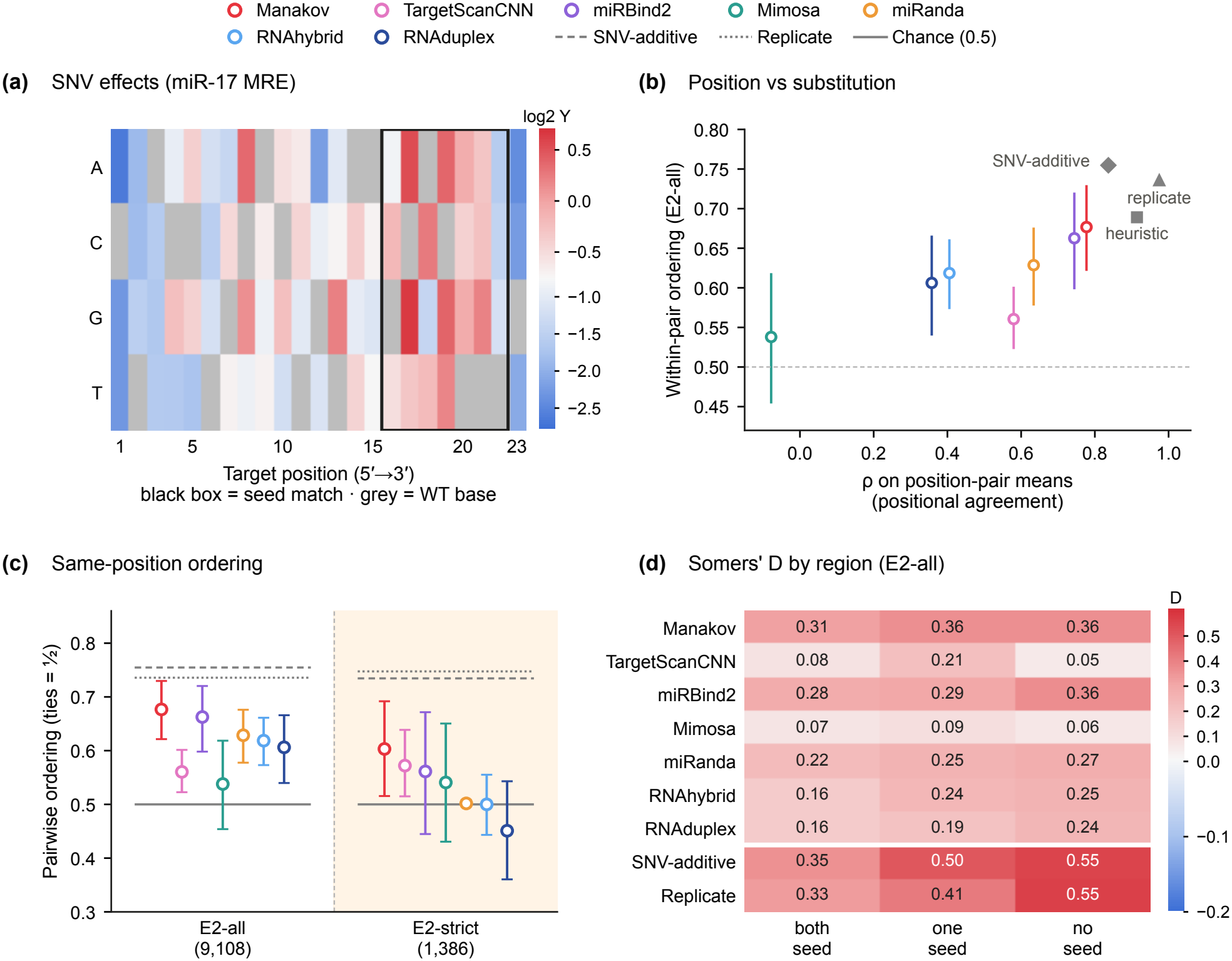
Positional versus substitution-specific agreement with the miSFIT landscape (miR-17 MRE). (a) Measured SNV effects (log_2_ relative abundance *Y* ; higher means weaker repression) by position and substituted base, centred (white) at the median; grey, WT base; black box, positions pairing with miRNA nucleotides 2–8. (b) For 2,277 DNVs, positional agreement (Spearman *ρ* on 253 position-pair means) against ordering within position pairs (E2-all). Grey markers are references: the out-of-fold sequence heuristic, the SNV-additive reference and replicate agreement. (c) Pairwise ordering over all 9,108 within-pair comparisons (E2-all) and over 1,386 comparisons matched on position pair, G·U status and ΔGC (E2-strict; shaded, primary); ties count 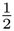 ; error bars, 23-position node bootstrap 95% CIs. The heuristic ties every E2-strict comparison and is not shown there. (d) Somers’ *D* on E2-all by the number of mutated positions in the seed match; bottom rows, SNV-additive reference and replicate agreement.

Comparing variants within the same position pair removes positional information (Fig. 3b, c). On E2-all, six predictors had intervals above 0.5; the best were the Manakov CNN (0.677 [0.621, 0.730]) and miRBind2 (0.663 [0.598, 0.720]), and Mimosa (0.538 [0.454, 0.619]) was the exception. None exceeded the sequence heuristic (0.689), whose pairing and composition features still vary within a position pair. The SNV-additive reference (0.755) and replicate agreement (0.736) lay well above all predictors.

E2-strict also matches the heuristic’s features, so the heuristic ties every comparison. Here the classical tools lost all discrimination: RNAhybrid scored 0.500, miRanda 0.502 (mostly ties) and RNAduplex 0.451 [0.360, 0.543]. Their within-pair ordering on E2-all had therefore come almost entirely from distinguishing G·U wobble pairs from mismatches. Among the learned models, only the Manakov CNN (0.603 [0.516, 0.692]) and TargetScanCNN (0.572 [0.515, 0.639]) stayed above chance. Every predictor fell significantly below the SNV-additive reference (0.734), which approaches replicate agreement (0.747). The smallest gaps were those of the Manakov CNN (*−*0.131 [*−*0.234, *−*0.016]) and TargetScanCNN (*−*0.162 [*−*0.240, *−*0.066]).

Splitting position pairs by the number of substitutions in the seed match shows where the shortfall lies (Fig. 3d). When both substitutions fall in the seed, replicate agreement is itself low (0.664) and the Manakov CNN (0.655) comes close to it. When neither does, replicate agreement rises to 0.777, while the predictors stay at 0.52–0.68.

Rank correlation with a mutagenesis landscape is therefore mostly positional. Ranking substitutions at the same positions is the hardest endpoint in the benchmark: only two predictors keep detectable sequence-specific ordering, the shortfall is concentrated outside the seed, and measured single-variant effects remain a better guide than any predictor.

### 5.3 Architecture: seed and 3′ changes are captured, offset changes are not

In brief, predictors respond to changes in seed pairing and, with one exception, to changes in 3′ pairing, but not to changes in offset.

The three axes differ in size, label balance and effect size (Fig. 4a). The majority direction accounts for 54.8% of seed-axis pairs, 62.2% of 3′-axis pairs and 69.6% of offset-axis pairs.

**Fig. 4.**
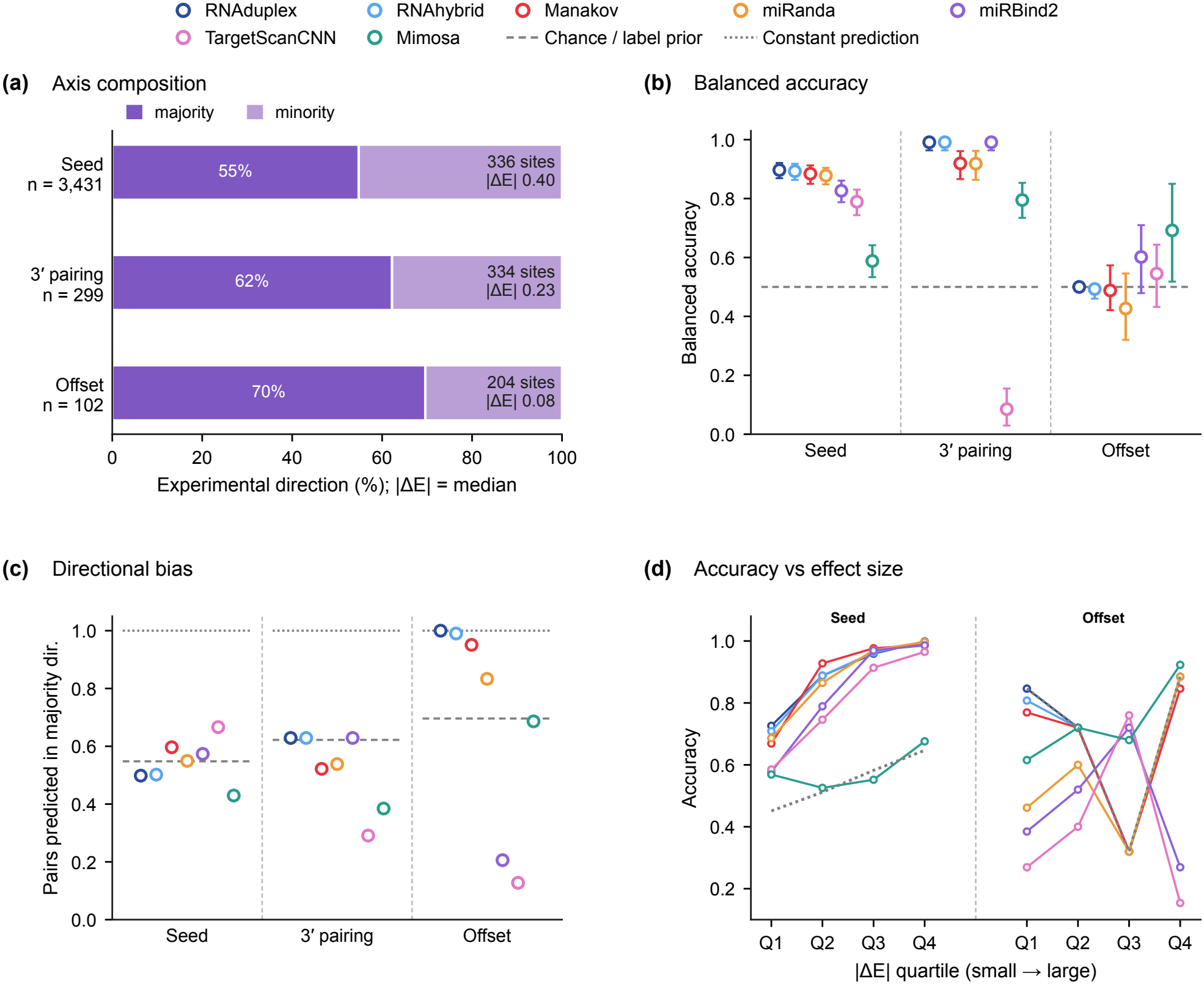
Directional bias and balanced accuracy across the Hall targeting axes (3,832 determinate pairs from 336 sites). (a) Share of pairs in the majority direction, with the number of sites and the median |Δ*E*|. (b) Balanced accuracy; any constant prediction scores 0.5 (dashed). Error bars: site-node bootstrap 95% CIs. (c) Fraction of pairs predicted in the majority direction; dashed, label balance; dotted, every pair in the majority direction. (d) Accuracy by |Δ*E*| quartile on the seed and offset axes; on the dotted line (constant majority prediction) a model does not discriminate between pairs.

On the seed and 3′ axes, balanced accuracy closely tracked accuracy (Fig. 4b), so performance there is not an artefact of label imbalance. Five predictors reached 0.83– 0.90 on the seed axis, against 0.789 for TargetScanCNN and 0.588 for Mimosa. RNAduplex, RNAhybrid and miRBind2 reached 0.991 on the 3′ axis. Seed-axis accuracy rose with effect size for every predictor except Mimosa, from 0.58– 0.73 in the smallest |Δ*E*| quartile to 0.96–1.00 in the largest (Fig. 4d). The exception on the 3′ axis is TargetScanCNN. Its balanced accuracy of 0.085 [0.029, 0.155] means that it ordered nearly every 3′-pairing pair in the wrong direction. Its input encodes only miRNA nucleotides 1–10, so it cannot represent 3′ pairing, and changes there reach it only through the flanking 12-nt windows.

The offset axis behaves differently. RNAduplex assigned all 102 pairs to the majority direction, RNAhybrid 99.0% and the Manakov CNN 95.1% (Fig. 4c). Their offset accuracies (0.696, 0.686 and 0.667) therefore equal or fall below the label prior, and their balanced accuracies are at chance (0.500, 0.493 and 0.488). Their accuracy follows the constant-prediction curve across |Δ*E*| quartiles (Fig. 4d). miRBind2 showed the opposite bias and assigned only 20.6% of pairs to the majority direction. Its low accuracy (0.471) hides a balanced accuracy of 0.602 [0.479, 0.710], which is above chance under the pair bootstrap (0.532–0.668) but not under the more conservative site bootstrap. TargetScanCNN had a similar opposite bias (12.7% of pairs in the majority direction) without discrimination (0.545 [0.432, 0.643]). Mimosa was the only predictor whose offset balanced accuracy exceeded chance under both schemes (0.692 [0.518, 0.850]).

Predictors therefore respond reliably to changes in seed pairing, and most of them to changes in 3′ pairing. On the offset axis, apparent differences between predictors mostly reflect directional defaults, not discrimination.

### 5.4 Effect detection: six predictors flag real effects when scores are compared by rank

In brief, six predictors change their scores more for Hall site pairs with a reproducible effect than for pairs without one; Mimosa barely does.

RNAduplex (0.748 [0.713, 0.782]), RNAhybrid (0.737), miRBind2 (0.695), the Manakov CNN (0.693 [0.650, 0.737]), TargetScanCNN (0.692) and miRanda (0.672) all had intervals above 0.5; Mimosa reached 0.545 [0.507, 0.586] and the pairing-loss reference 0.623 [0.580, 0.667]. The seed-class reference reached 0.645 [0.612, 0.677]; on the 3,816 pairs of equal seed-match class (2,640 with and 1,176 without a reproducible effect), where it ties, the duplex-energy tools reached 0.69–0.71 and miRanda, miRBind2, the Manakov CNN and TargetScanCNN 0.61–0.63, whereas Mimosa (0.532 [0.492, 0.575]) was at chance (post hoc). Scale matters: on raw probabilities the Manakov CNN scored 0.470 [0.425, 0.521], but on logits 0.744, because nearly half of its site scores exceed 0.95 (Supplementary Table S6). Probability differences can thus hide a classifier’s effect detection, so score changes should be compared by rank.

### 5.5 Robustness to training-data overlap and input conventions

No miSFIT or Hall sequence overlapped any training set. In miRVerified, 311 of the 1,895 records overlapped a positive example of the Manakov2022 training split used by the Manakov CNN and miRBind2, and 193 overlapped Mimosa’s training set. Only 10 and 1 of these, respectively, were noncanonical. Excluding them left noncanonical concordance almost unchanged: 0.773 [0.703, 0.839] for the Manakov CNN, 0.756 [0.683, 0.824] for miRBind2 and 0.613 [0.542, 0.687] for Mimosa (Supplementary Section S2). Overlap therefore cannot explain the gap to the classical tools.

TargetScanCNN depends on the model’s end-padding convention: without it, its overall Task-1 concordance falls from 0.977 to 0.570 and its E2-strict from 0.572 to 0.496, while its Task-3 values change by at most 0.005 (Supplementary Table S5).

### 5.6 Capability profiles and scenario guidance

No predictor performs well on every task (Table 2). The classical tools reach Somers’ *D* of 0.84–0.90 on noncanonical sites and Youden’s *J* of 0.76–0.79 on the seed axis. Under strict matching (*D* from *−*0.10 to 0.00) and on the offset axis (*J* from *−*0.15 to 0.00), they score essentially zero. The Manakov CNN has the highest strict-matching *D* (0.21), well below the SNV-additive reference (0.47). TargetScanCNN has the second-highest strict-matching *D* (0.14) and a seed-axis *J* of 0.58, but a strongly negative *J* on the 3′ axis (*−*0.83). Mimosa is low on every task (*D* or *J* of 0.08–0.23) except the offset axis (*J* = 0.38). Each family therefore has a distinct profile of strengths and blind spots, which a single leaderboard would hide.

These profiles translate into guidance for choosing a predictor when interpreting a target-site variant (Table 3). Edits that destroy a canonical seed match and changes in seed or 3′ pairing are well served by most predictors. On noncanonical sites the classical tools are the safer choice. Compared by rank, the size of a score change signals whether an edit matters for all predictors but Mimosa. No predictor reliably ranks substitutions at the same positions, where measured single-variant effects are a much better guide, or responds to changes in seed–3′ spacing; the limits of this guidance are discussed in Section 6.

## 6 Discussion

### What conventional metrics hide

On all three resources, much of what looks like perturbation-response ability is reproduced by information that needs no predictor: whether the mutation destroys a seed match, which positions are mutated, and which direction is more common. This does not make the predictors uninformative. Rather, the differences between predictor families, and hence the guidance in Table 3, become visible only after this information is controlled for; a single conventional score would have ranked the predictors differently on each resource.

#### Scope of the guidance

Four limits apply to Table 3. First, Task 1 contains only loss-of-function mutations, so it measures whether a predictor detects a disruption, not whether it avoids false alarms on neutral variants; effect detection on the Hall panel addresses this only in part, because its comparison pairs have small, not proven null, effects. Second, the ordering result comes from a single, perfectly complementary miR-17 element. Such extensive pairing is atypical of natural sites and can support AGO2-catalysed slicing [1], so the result may not transfer to seed-type sites. Third, all three resources use reporter constructs with designed or curated mutations, whereas variant interpretation usually concerns natural 3′UTR variants in their genomic context; an evaluation of dbMTS score differences against clinical labels found weak or no discrimination [11], consistent with our findings but indirect. Fourth, we did not evaluate TargetScan context++ [20], the score family used by dbMTS and PolymiRTS, because several of its features, such as the position of the site within the 3′UTR, the 3′UTR length and conservation, are undefined for the isolated sites of Tasks 1 and 2.

#### Possible reasons for the profiles

The following explanations are consistent with the results but were not tested directly. A duplex-energy or alignment score responds to any edit that breaks base pairing, wherever it falls, so it orders the curated noncanonical pairs, most of which replace paired positions with mismatches, almost perfectly. Its lead over the pairing-loss reference on two resources shows that it uses more than the number of lost pairs. At a fixed position, however, such scores separate substitutions mainly by G·U wobble versus mismatch, so nothing remains once that is matched (E2-strict). The learned binding classifiers show the reverse pattern. They were trained to separate bound from unbound sites, not to score how much an edit weakens a site, which is consistent with their weaker results on noncanonical edits; yet the Manakov CNN is, with the affinity model TargetScanCNN, one of only two predictors with detectable strict-matching signal. Training on measured binding affinity, as TargetScanCNN does [21], did not close the noncanonical gap (*D* = 0.57), and its failure on the 3′ axis is consistent with an input window that covers only miRNA nucleotides 1–10.

#### Targets for model development

The benchmark identifies five concrete gaps: direction calls on noncanonical sites, where the learned models trail the classical tools; score changes that reflect whether an edit matters, which Mimosa lacks and which the Manakov CNN shows only on a rank or logit scale; ranking of substitutions at the same positions, where the best predictor remains 0.131 below the SNV-additive reference; representation of 3′ pairing in affinity models; and directional defaults when effects are small, as on the offset axis. A model meant for variant interpretation needs a quantitative objective and an input that covers 3′ pairing.

#### Recommendations for perturbation benchmarks

Alongside any conventional metric, we recommend reporting four references: (i) a lookup rule for the dominant mechanism (here, seed disruption) and, where edits break pairing, a simple pair count; (ii) a position-only or simple-feature heuristic for mutagenesis landscapes, with within-position and feature-matched comparisons; (iii) the label prior and balanced accuracy for any directional endpoint; and (iv) replicate agreement as a ceiling. Where replicates identify edits without a reproducible effect, effect detection should be reported alongside direction, on a scale-free basis such as within-predictor ranks. The construction in Section 3.3 applies to any benchmark in which a known mechanism, the position of an edit or label imbalance can stand in for the quantity of interest.

#### Limitations

The miSFIT library covers one response element and the Hall panel two miRNAs, so the quantitative conclusions apply to these sequence spaces. The noncanonical stratum of miRVerified is defined from sequence and does not coincide with the source’s own seed annotation, and the pairing-loss reference for it was defined post hoc. Effect detection was added after the main analysis, and its rank transform and seed-class check were chosen after the first effect-detection results. In Task 3 the classical tools and the learned models scored different input windows (Supplementary Section S4). TargetScanCNN’s training affinities include both Hall miRNAs, yet its seed-axis balanced accuracy (0.789) remained below that of the duplex-energy tools. The overlap audit used an exact-match criterion and would not detect near-duplicates. For short Task-1 sites, the learned models rely on their encoders’ native fill, which may differ from their training contexts.

## 7 Conclusion

miRNA target-site predictors are used to interpret target-site variants, but whether their score changes follow measured functional effects had not been tested. Benchmarking this property against predictor-free references on three experimental resources shows that conventional metrics on perturbation data mostly measure shortcuts, and that once these are controlled, no predictor is reliable in every scenario: classical tools lead on noncanonical sites but cannot rank substitutions, and probability differences hide the effect detection of a learned classifier. The choice of predictor should therefore follow the variant scenario. The released benchmark, the guidance in Table 3 and the reference-control construction, which applies to any perturbation benchmark, give users a basis for that choice and developers concrete targets.

## Data and Code Availability

Code, frozen predictor scores, processed miSFIT and Hall inputs (CC BY 4.0) and the script that regenerates every reported number are available at https://github.com/YihangHu2004/mirna-perturbation-benchmark (archived on Zenodo, https://doi.org/10.5281/zenodo.24747041). miRVerified sequences are not redistributed; they are obtained from the original provider [17] and the cohort is rebuilt by the released code. Model weights are obtained from their providers; their SHA-256 hashes are listed in Supplementary Table S1.

## Acknowledgments

This work was supported by the National Natural Science Foundation of China (No. 52407188), the Guangdong Basic and Applied Basic Research Foundation (No. 2026A1515030036), the Peng Cheng Distinguished Talent Funding Program of Shenzhen, and Start-up Funding from Shenzhen University of Advanced Technology. AI-based assistants (Claude, Anthropic; Codex, OpenAI) were used to help write analysis code and to edit the language of the manuscript. The authors designed the study, checked every analysis and reported value against the released code, and take full responsibility for the content.

## Supplementary Material for “Beyond Binding: Defining and Benchmarking Site-Level Perturbation Response in miRNA Target-Site Predictors”

✦

This document contains Supplementary Sections S1–S4 and Supplementary Tables S1–S7. Section and table numbers are referred to in the main text. All values are generated from the frozen predictions by the released analysis script; abbreviated SHA-256 hashes give the first 16 hexadecimal characters, and full hashes are listed in the release manifest.

## S1 Predictor Identities and Input Contracts

Each predictor was executed from a frozen implementation without retraining, fine-tuning or calibration on any benchmark data. Table S1 records the version or source commit, the artifact that determines the scores (checkpoint or executable) and its hash, the runtime, the score orientation, and Task-1 coverage. Table S2 records how each task’s sequences were presented to each predictor.

**TABLE S1.** Predictor Identities, Score Orientation and Task-1 Coverage.

| Predictor | Version / source | Scoring artifact (SHA-256, first 16 hex) | Runtime | Oriented score (larger = stronger) | Task 1 scored |
|---|---|---|---|---|---|
| RNAduplex [1] | ViennaRNA Python bindings 2.7.0 | native extension, cc511664615adc5e (no checkpoint) | macOS arm64, Python 3.12.14 | −MFE | 1,895/1,895 |
| RNAhybrid [2] | RNAhybrid 2.1.2 | compiled executable, 874769526c1eff28 | macOS arm64 | −MFE | 1,895/1,895 |
| miRanda [3] | miRanda 3.3a (Bioconda build hbdacb55_9); options -sc 0 -en 0 | executable, 3163f76a8d078169 | macOS arm64 | maximum local alignment score | 1,881/1,895 |
| miRBind2 [4] | official pairwise one-hot model | checkpoint dated 2026-01-05 (.pt), d02aa734a1f612e5 | PyTorch 2.5.1, Python 3.12.14 | binding probability | 1,895/1,895 |
| Manakov CNN [5], [6] | miRBench 1.0.3 (CNN_Manakov), commit 6a9c9cc | Keras checkpoint (v7), 7db5e293f980cecf | TensorFlow 2.13.0 | binding probability | 1,895/1,895 |
| Mimosa [7] | official repository, commit 34188fb | model.pth, 7d224af6db24ae52 | PyTorch | class-1 probability | 1,895/1,895 |
| TargetScanCNN [8] | miRNA_models repository [8], commit 5b034b0; inference as in miRBench 1.0.3 | model-100: meta 20a90036c49950a6; index b6d4904694469024; data 9b8e37bae06d1700 | TensorFlow 2.16.2 (TF1 compatibility graph) | maximum predicted log *K*<sub>*A*</sub> over 12-nt windows | 1,887/1,895 |

MFE, minimum free energy. Task-1 failures (miRanda 14; TargetScanCNN 8, targets shorter than 12 nt) are reported as failures and excluded from the denominator. All predictors scored all 2,347 Task-2 sequences (wild type, 69 SNVs and 2,277 DNVs) and all 8,620 Task-3 inputs (431 sites × 20 contexts).

## S2 Training-Data Overlap Audit

**Criterion**. The criterion was fixed before any outcome was examined. A benchmark target overlaps a training example when the example has the same miRNA (identical nucleotides 1–20) and its target sequence contains an exact *k*-mer of the benchmark target, with *k* = min(20, target length). Targets shorter than 15 nt were not assessed. A benchmark unit is flagged when its WT or MUT target overlaps. Training sets audited: the Manakov2022 training split distributed with miRBench [6], used by the Manakov CNN and miRBind2 [4], and the miRAW training set distributed with Mimosa [7]. “Positive” counts overlaps with positive (interacting) training examples only; “any” counts overlaps with positive or negative examples. TargetScanCNN was trained on AGO-RBNS 12-mer affinities rather than on target-site sequences and is discussed in the main-text Limitations.

### Sensitivity

Excluding the flagged (positive-overlap) records changed concordance only slightly (Table S4); the exclusions remove 10 (5.5%; Manakov2022) and 1 (0.5%; miRAW) of the 182 noncanonical records.

**TABLE S2.** Input Presentation by Task.

| Predictor | Tasks 1 and 2 (isolated site or 23-nt MRE) | Task 3 (Hall reporter) |
|---|---|---|
| RNAduplex, RNAhybrid, miRanda | miRNA and site sequence, uppercase RNA; no padding and no synthetic flanks | full 175-nt reporter sequence for each context |
| miRBind2 | native pairwise one-hot encoding of a 50-nt target and 28-nt miRNA; right fill with unknown tokens | fixed 50-nt locus containing the site |
| Manakov CNN | native 50 × 20 binding matrix; zero fill | fixed 50-nt locus containing the site |
| Mimosa | native right fill with X to a 40-nt target and 30-nt miRNA | fixed 40-nt locus containing the site |
| TargetScanCNN | first 10 nt of the miRNA paired with every 12-nt window of the target; target padded with three unknown tokens (XXX) at each end (Section S3) | the 50-nt locus given to the Manakov CNN, padded in the same way |

For the learned models, fills are model-internal missing tokens, not biological sequence. In Task 3, every site score is the mean of its 20 context scores. Excluded predictors: the original miRBind requires a 50-nt target [9] and TargetNet a target longer than 40 nt [10]; neither can represent the short Task-1 sites without inventing flanking sequence, and both were excluded before any results were inspected.

**TABLE S3.**
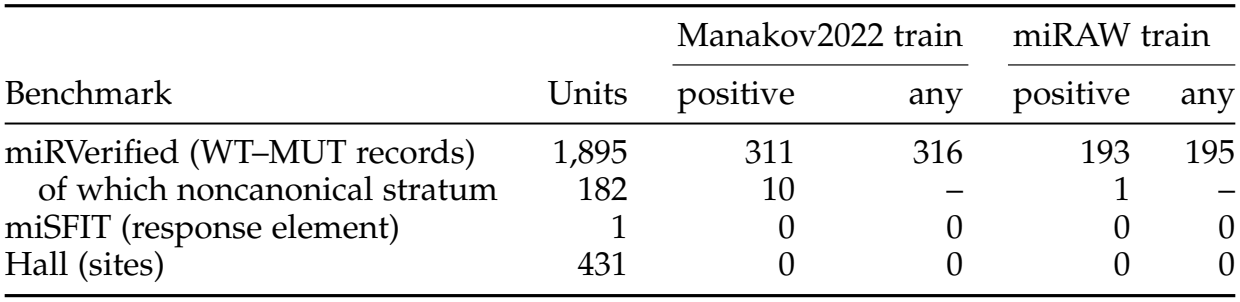
Overlap between Benchmark Units and Training Sets.

**TABLE S4.**
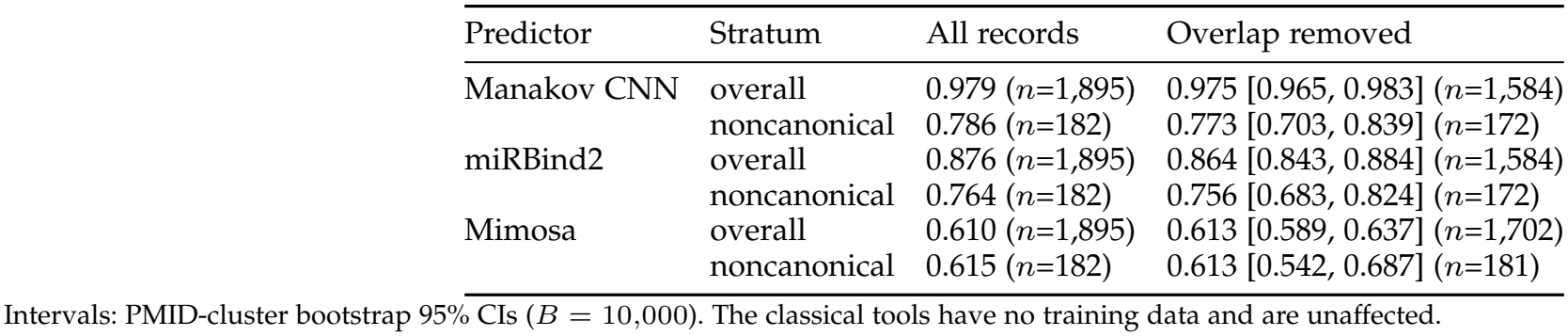
miRVerified Concordance with and without Overlapping Records.

| Predictor | Stratum | All records | Overlap removed |
|---|---|---|---|
| Manakov CNN | overall | 0.979 (*n*=1,895) | 0.975 [0.965, 0.983] (*n*=1,584) |
|  | noncanonical | 0.786 (*n*=182) | 0.773 [0.703, 0.839] (*n*=172) |
| miRBind2 | overall | 0.876 (*n*=1,895) | 0.864 [0.843, 0.884] (*n*=1,584) |
|  | noncanonical | 0.764 (*n*=182) | 0.756 [0.683, 0.824] (*n*=172) |
| Mimosa | overall | 0.610 (*n*=1,895) | 0.613 [0.589, 0.637] (*n*=1,702) |
|  | noncanonical | 0.615 (*n*=182) | 0.613 [0.542, 0.687] (*n*=181) |

Intervals: PMID-cluster bootstrap 95% CIs (*B* = 10,000). The classical tools have no training data and are unaffected.

## S3 TargetScanCNN End-Padding Sensitivity

TargetScanCNN scores a target by pairing the first 10 nt of the miRNA with every 12-nt window of the target and taking the maximum predicted log affinity. The checkpoint was trained with 12-mers whose first or last one to three positions are an unknown-base token, so that sites at a sequence end can be scored [8]. Our main analysis follows this convention by padding every target with three unknown tokens at each end. Without padding, a seed match at the 3′ end of an isolated site, as in short curated miRVerified sites and the 23-nt miSFIT element, never falls entirely inside a 12-nt window, and the maximum is taken over unrelated windows. Table S5 reports TargetScanCNN on all tasks under both conventions; no value for any other predictor depends on this choice.

## S4 Additional analyses on the Hall Panel

**Analysis plan**. Effect detection and the Hall check of the pairing-loss reference were added after the main analysis. Their pair sets, metrics and decision rules were specified in writing before either was computed, when the Hall direction results were already known; the plan is released with the code. The rank transform and the seed-class check below were chosen after the first effect-detection results. All analyses use the site-node bootstrap of the main text (*B* = 10,000).

### Effect detection and score scale

*P* ^+^ is the 3,832 determinate pairs and *P* ^0^ the 1,208 pairs whose replicate differences disagree in sign; replicate disagreement marks a small or absent effect, not a proven zero effect. The pre-specified metric was the AUC of |Δ*S*| on each predictor’s native scale, ties counted 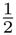 (Table S6, third column). Because |Δ*S*| compared across pairs with different WT sites is not invariant to monotone rescaling of a predictor’s score, the main text instead uses the AUC of the absolute difference of within-miRNA percentile ranks among the 336 evaluation sites, which depends only on the order of site scores (first column). The change matters for the Manakov CNN: on probabilities it scored 0.470, at chance, but 0.693 on ranks and 0.744 on logits, because 47% of its site scores exceed 0.95. For the other predictors the rank and native values differ by at most 0.12 and lead to the same conclusions; Mimosa stays near chance on every scale.

**TABLE S5.** TargetScanCNN with and without End Padding.

| Task | Metric | *n* | Padded (main text) | Unpadded |
|---|---|---|---|---|
| miRVerified | concordance, overall | 1,887 | 0.977 | 0.570 [0.547, 0.593] |
|  | canonical stratum | 1,688 | 1.000 | 0.576 [0.552, 0.600] |
|  | noncanonical stratum | 182 | 0.786 [0.722, 0.849] | 0.514 [0.451, 0.579] |
|  | WT / tie / MUT calls | 1,887 | 1,832 / 25 / 30 | 832 / 488 / 567 |
| miSFIT | Spearman *ρ*, SNVs | 69 | 0.511 | 0.201 |
|  | Spearman *ρ*, DNVs | 2,277 | 0.452 | 0.190 |
|  | Spearman *ρ*, position-pair means | 253 | 0.580 | 0.182 |
|  | E2-all | 9,108 | 0.560 | 0.537 |
|  | E2-strict | 1,386 | 0.572 [0.515, 0.639] | 0.496 [0.415, 0.573] |
| Hall | balanced accuracy, seed axis | 3,431 | 0.789 | 0.792 |
|  | balanced accuracy, 3′ axis | 299 | 0.085 | 0.081 |
|  | balanced accuracy, offset axis | 102 | 0.545 | 0.545 |
|  | balanced accuracy, all pairs | 3,832 | 0.724 | 0.726 |

Intervals: miRVerified, PMID-cluster bootstrap; miSFIT, 23-position node bootstrap (*B* = 10,000). Eight Task-1 records with targets shorter than 12 nt are failures under both conventions. Hall values barely change because the 50-nt loci place every site away from the sequence ends.

### Seed-class check

Pairs that change the seed-match class tend to have larger effects, so a predictor-free score could separate *P* ^+^ from *P* ^0^ without modelling a specific edit. We therefore added a *seed-class-change reference*, the absolute change in seed-match class between the two sites, and recomputed effect detection on the pairs whose two sites have the same seed-match class, where this reference ties on every pair (Proposition 1(a) of the main text). Table S6, second and fourth columns, gives the result. On the rank scale every predictor except Mimosa remains above chance.

**TABLE S6.** Effect Detection on the Hall Panel: Rank Scale (Main Text), Native Scale (Pre-Specified) and Logit Scale.

| Predictor or reference | Rank, all pairs<br>(main text) | Rank, same seed class | Native, all pairs<br>(pre-specified) | Native, same seed class | Logit, all pairs |
|---|---|---|---|---|---|
| RNAduplex | 0.748 [0.713, 0.782] | 0.706 [0.665, 0.747] | 0.773 [0.735, 0.808] | 0.720 [0.673, 0.763] | – |
| RNAhybrid | 0.737 [0.701, 0.772] | 0.688 [0.648, 0.728] | 0.771 [0.735, 0.805] | 0.711 [0.667, 0.753] | – |
| miRanda | 0.672 [0.632, 0.711] | 0.611 [0.567, 0.654] | 0.789 [0.752, 0.823] | 0.716 [0.668, 0.762] | – |
| Manakov CNN | 0.693 [0.650, 0.737] | 0.625 [0.577, 0.675] | 0.470 [0.425, 0.521] | 0.449 [0.401, 0.502] | 0.744 [0.703, 0.785] |
| miRBind2 | 0.695 [0.654, 0.735] | 0.627 [0.580, 0.672] | 0.714 [0.667, 0.758] | 0.640 [0.586, 0.691] | 0.741 [0.699, 0.780] |
| Mimosa | 0.545 [0.507, 0.586] | 0.532 [0.492, 0.575] | 0.513 [0.446, 0.583] | 0.493 [0.424, 0.562] | 0.555 [0.506, 0.606] |
| TargetScanCNN | 0.692 [0.656, 0.727] | 0.609 [0.563, 0.652] | 0.733 [0.692, 0.773] | 0.631 [0.578, 0.683] | – |
| Constant score | 0.500 | 0.500 | 0.500 | 0.500 | – |
| Seed-class-change reference | 0.645 [0.612, 0.677] | 0.500 (ties) | 0.644 [0.611, 0.676] | 0.500 (ties) | – |
| Pairing-loss reference | 0.623 [0.580, 0.667] | 0.594 [0.549, 0.640] | 0.652 [0.606, 0.698] | 0.618 [0.570, 0.665] | – |

AUC for separating determinate (3,832) from indeterminate (1,208) pairs; same seed class: 3,816 pairs (2,640 vs 1,176). Estimate [site-node bootstrap 95% CI]. Rank: absolute difference of within-miRNA percentile ranks of site scores among the 336 evaluation sites. Native: absolute difference of site scores on each predictor's own scale. Logit: probability-output models only; logit of each context probability, clipped to [10<sup>−6</sup>, 1 − 10<sup>−6</sup>], averaged over contexts. With clipping at 10<sup>−4</sup>, Mimosa gives 0.500 [0.438, 0.561] (27% of its context scores are within 10<sup>−6</sup> of 0 or 1); the other two models are unchanged. Only the native all-pairs column was pre-specified.

**TABLE S7.** Balanced Accuracy on Hall Pairs with an Unchanged Seed-Match Class.

| Predictor or reference | Balanced accuracy (*n* = 2,640) |
|---|---|
| RNAduplex | 0.856 [0.821, 0.887] |
| RNAhybrid | 0.848 [0.813, 0.880] |
| miRanda | 0.832 [0.794, 0.864] |
| Manakov CNN | 0.842 [0.804, 0.875] |
| miRBind2 | 0.765 [0.719, 0.806] |
| Mimosa | 0.598 [0.542, 0.651] |
| TargetScanCNN | 0.625 [0.572, 0.673] |
| Pairing-loss reference (Watson–Crick) | 0.613 [0.542, 0.685] |
| Pairing-loss reference (Watson–Crick and G·U) | 0.666 [0.599, 0.733] |
| *Paired contrasts* |  |
| Pairing-loss minus mean(Manakov CNN, miRBind2) (primary) | −0.191 [−0.273, −0.109] |
| Classical tools minus pairing-loss (secondary) | 0.232 [0.155, 0.309] |

Estimate [site-node bootstrap 95% CI]. A tie in the reference’s score difference receives half credit.

### Pairing-loss reference on the Hall panel

The stratum is the 2,640 determinate pairs whose two sites have the same seed-match class (2,239 seed-axis, 299 3′-axis and 102 offset-axis pairs), the analogue of the miRVerified noncanonical stratum. The pre-specified primary test was the balanced accuracy of the pairing-loss reference minus the mean balanced accuracy of the Manakov CNN and miRBind2, with replication declared if the paired 95% CI lay above 0 and reversal if it lay below 0. The contrast was *−*0.191 [*−*0.273, *−*0.109]: by the pre-specified rule, a reversal. We therefore make no claim in the main text that learned models fall below a pairing count. The secondary contrast reported in the main text, the classical tools minus the pairing-loss reference, was 0.232 [0.155, 0.309]. Table S7 lists the balanced accuracies on this stratum.

### Further pre-specified analysis

The plan also specified a seed-then-pairing rule, a fixed score that ranks sites by seed-match class and breaks ties by the pairing count. It is not used in the main text; its results are included in the release.

### Input windows in Task 3

The classical tools scored the full 175-nt reporter, whereas the learned models scored a 50-nt locus (40 nt for Mimosa) and their scores were averaged over the 20 contexts of each site. Averaging can reduce the spread of |Δ*S*| between sites, so effect-detection values from the two input conventions should be compared with caution.

## Notes

https://github.com/YihangHu2004/mirna-perturbation-benchmark

https://doi.org/10.5281/zenodo.24747041

### Competing Interest Statement

The authors have declared no competing interest.

### Summary of Updates

Updated the manuscript to the version submitted to IEEE Transactions on Computational Biology and Bioinformatics. Added two co-authors (Qingnan Xu and Xingqing Li) and updated author affiliations.

